# Targeting the methionine cycle to inhibit Hepatitis B virus replication

**DOI:** 10.64898/2026.12.14.773633

**Authors:** Xuanyi Shi, Steven E. Pilley, Edgar Esparza, George Wang, Whitaker Cohn, Peter J. Mullen

## Abstract

Chronic Hepatitis B virus infection affects approximately 254 million individuals worldwide. Current treatments using nucleos(t)ide analogs are efficient in inhibiting viral replication, however these treatments are not effective against most cases of chronic infection. An alternative approach could be to target metabolism, as viruses rewire host metabolism to obtain nucleotides, amino acids and lipids required for replication. One potential metabolic target is the methionine cycle. The hepatitis B virus X protein (HBx) induces expression of MAT2A, the enzyme that converts methionine to SAM, suggesting that HBV upregulates methionine metabolism during infection, but it is not known whether this represents a targetable vulnerability. To directly test this, we used two approaches: 1. Inhibiting the conversion of methionine to SAM using the small-molecule MAT2A inhibitor AG-270; and 2. Methionine restriction. In UP7-4 cells (HBV replicating derivative from HepG2), AG-270 reduced the labeled SAM levels in a dose-dependent manner while maintaining methionine levels, suggesting on-target inhibition. Metabolomic profiling showed changes beyond SAM: hypoxanthine and inosine levels were reduced the most, whereas glycerophospholipid metabolism was the only pathway increased at both doses, with accumulation of CDP-choline and phosphoethanolamine. AG-270 reduced intracellular HBV DNA, preC/pgRNA, and HBeAg at concentrations that did not impair cell proliferation, and methionine restriction phenocopied these effects. Our findings reveal methionine metabolism as a requirement for HBV replication and suggest that MAT2A inhibition limits two resources the virus depends on, purine nucleotides and phosphatidylcholine synthesis. Because MAT2A inhibitors are already in clinical testing, targeting host methionine metabolism represents a potential therapeutic strategy against HBV.

## Introduction

Hepatitis B virus (HBV) is a partially double-stranded DNA virus of the *Hepadnaviridae* family and a leading cause of chronic liver diseases worldwide. There were an estimated 254 million people worldwide living with chronic HBV in 2022, with 65% of the disease burden found in the African and Western Pacific regions (1, 2). Persistent HBV infection drives chronic liver inflammation and fibrosis that can progress to cirrhosis and hepatocellular carcinoma (HCC), causing 1.1 million deaths annually (3). Although effective treatments for HBV infection are available, such as the nucleos(t)ide analogues and pegylated interferon-α that suppress viral replication but rarely achieve a functional cure (4).

Viruses hijack host cell metabolism to obtain the nucleotides, amino acids, and lipids needed for replication (5,13,44). HBV reprograms several host metabolic pathways including upregulation of hexosamine biosynthesis pathway, phosphatidylcholine (PC) biosynthesis, glutamine metabolism, central carbon and nucleotide metabolism, and oxidative stress pathways, to both fuel replication and evade immune surveillance (6–8). One key pathway is the methionine cycle, which converts methionine to SAM, the universal methyl donor, by methionine adenosyltransferase (MAT) enzymes (9). SAM provides methyl groups to methyltransferases involved in DNA, histone, protein and metabolite methylation and its availability regulates gene expression and chromatin architecture, oncogenesis, and innate immune signaling (10–12). The methionine cycle also feeds into the transsulfuration pathway, which generates cysteine and glutathione, polyamine metabolism, which promotes cell growth and protein translation, and the folate cycle, which supports purine and pyrimidine synthesis (9). A previous study shows that Epstein-Barr virus (EBV) relies on methionine and folate metabolism to maintain viral latency and to drive primary B cell growth transformation (13). One recent study also shows the HBV protein HBx can promote the conversion of methionine to SAM by increasing MAT2A transcription and expression (14). However, it is not known whether HBV requires MAT2A for replication. In this study, we addressed this using MAT2A inhibition and methionine restriction, and show that both approaches reduced HBV replication.

## Results

### MAT2A inhibition with AG-270 reduces SAM and causes metabolic rewiring in vitro

To determine whether pharmacological inhibition of MAT2A perturbs the methionine cycle in HBV-producing cells, and to define the metabolic consequences of inhibiting MAT2A, we treated cells with AG-270, a small molecule inhibitor of MAT2A. We first used UP7-4 cells, which are a stable HBV-producing human hepatoma cells generated from transfecting HepG2 cells with a genomic dimer of HBV DNA (15). MAT2A converts methionine to SAM (**Figure 1A**). To confirm MAT2A inhibition, we extracted metabolites from solvent or AG-270 treated UP7-4 cells cultured in media containing ^13^C_5_-methionine for 24 hours and determined MAT2A activity by measuring the amount of ^13^C_5_-SAM present using LC-MS-based metabolomics (**Figure S1A**). We used 0.1 µM and 1 µM of AG-270 because these concentrations are below the IC_50_ of AG-270 that we quantified in UP7-4 cells (**Figure S1B**) and consistent with doses used in other studies (16–18). AG-270 reduced M+5-labeled SAM levels in a dose-dependent manner, confirming MAT2A inhibition (**Figure 1B**).

**Figure 1.**
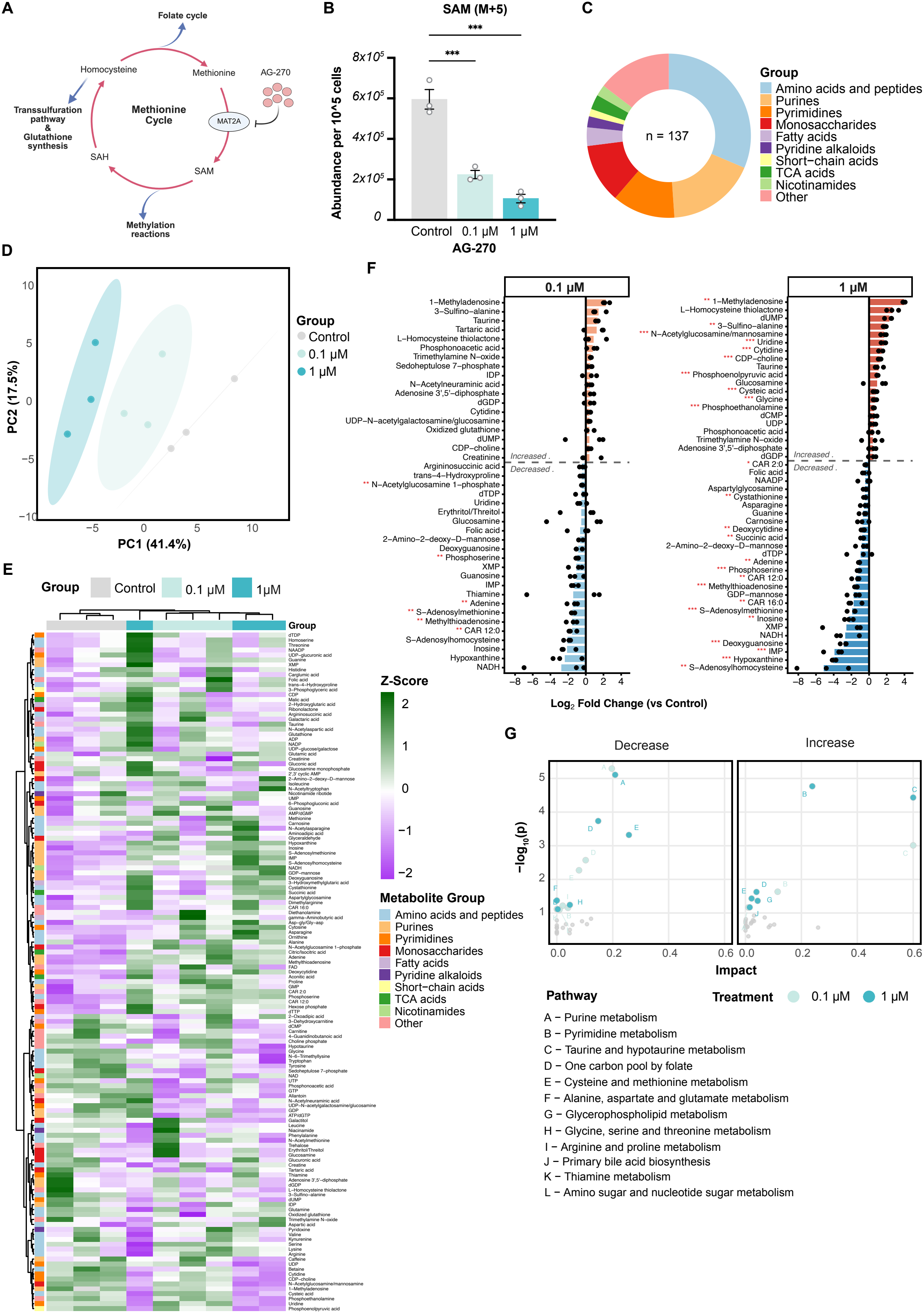
MAT2A inhibition induces metabolic rewiring in UP7-4 cells. (A) The methionine cycle showing the MAT2A inhibitor AG-270. (B) Abundance of M+5-labeled SAM derived from ^13^C_5_-methionine in UP7-4 cells treated with vehicle (control), 0.1 µM, or 1 µM AG-270. (C) Distribution of the 137 metabolites detected. (D) PCA of AG-270 treated UP7-4 cells. Color = treatment group. Each point is one biological replicate (n = 3 per group). Ellipses show 95% confidence regions. (E) Hierarchical clustering of all metabolites (rows) across samples (columns). (F) Metabolites with +/- 1.3-fold change versus control in cells treated with 0.1 µM (left) or 1 µM (right) AG-270. Blue = decrease, red = increase. Bars are mean log_2_ fold change and dots are individual biological replicates (n = 3). Asterisks indicate limma Benjamini–Hochberg FDR: *FDR < 0.1, **FDR < 0.05, ***FDR < 0.01. (G) Pathway analysis of metabolites that change in 0.1 µM AG-270 and 1 µM AG-270 treated cells compared to control. Color = treatment. (Left) decreased and (right) increased pathways groups. FDR < 0.1, log_2_ mean fold change < -0.38 or > 0.38. *p* values adjusted using the Benjamini–Hochberg method.

We next asked how AG-270 treatment affected UP7-4 cell metabolism using LC-MS based metabolomics. To answer this, we extracted metabolites from UP7-4 cells treated for 24 hours with solvent, 0.1 µM or 1 µM of AG-270. Our targeted analysis (43) detected 137 metabolites across multiple metabolite classes (**Figure 1C**). Each treatment group showed distinct, dose dependent metabolic profiles in both principal component analysis (PCA) (**Figure 1D**) and hierarchical clustering (**Figure 1E**). We also confirmed that SAM and SAH levels dropped in treated cells while methionine levels were maintained, further confirming that AG-270 prevented methionine from being converted to SAM by MAT2A. The levels of 5′-Methylthioadenosine (MTA), an intermediate of methionine salvage pathway produced during polyamine synthesis, were also reduced in AG-270 treated cells, suggesting that the reduced SAM pools caused a reduction in polyamine synthesis that generates 5′-methylthioadenosine (MTA) (**Figure S1C**). Both treatment groups also had reduced levels in purine bases and purine nucleosides, including adenine, hypoxanthine, inosine, IMP, XMP and deoxyguanosine, with hypoxanthine and inosine having the largest decreases of all detected metabolites in both treatment groups (**Figure 1F)**. Several other metabolites were significantly increased in 1 µM AG-270 group with fold changes greater than 2, including 1-Methyladenosine, 3-Sulfino-alanine, N-Acetylglucosamine/mannosamine, uridine, cytidine and CDP-choline (**Figure 1F**).

To determine the magnitude and direction of AG-270-induced changes in metabolic pathways, we performed differential abundance (DA) analysis (**Figure S1D)**. The DA score captures the overall direction of change within a pathway, while the mean effect (average log_2_FC of all metabolites in that pathway) reflects the magnitude and direction of those changes. After treatment with 0.1 μM AG-270, all pathways had negative mean effects, suggesting that low-dose MAT2A inhibition suppresses metabolic pathways. Cells treated with 1 μM AG-270, however, had both up- and downregulated metabolic pathways (**Figure S1D)**. Sulfur relay system and folate transport and metabolism were among the most decreased pathways at both doses, with folate transport showing the largest magnitude at 1 µM (**Figure S1E)**. As expected, cysteine and methionine metabolism was the most downregulated pathway in both groups with the greatest impact in the 1 µM (**Figure 1G**). Pathway impact analysis also identified purine metabolism as the most significantly decreased pathway at both doses (**Figure 1G**).

### MAT2A inhibition suppresses hepatocellular proliferation and HBV replication

We next asked whether the metabolic changes induced by AG-270 treatment were caused by reduced cell proliferation. To assess this, we treated UP7-4 cells with a range of concentrations of AG-270. There was no reduction in proliferation in cells treated with the doses used in our metabolomics studies, 0.1 µM and 1 µM AG-270 (**Figure 2A, 2B**). Whereas 10 µM AG-270 inhibited UP7-4 cell proliferation (**Figure 2A, 2B**). We then confirmed similar effects of AG-270 on proliferation in another model of HBV infection, Hep3B cells, which are human hepatoma cell line with integrated HBV DNA and expresses HBsAg but does not support productive viral replication (**Figure S2A** and **S2B**).

**Figure 2.**
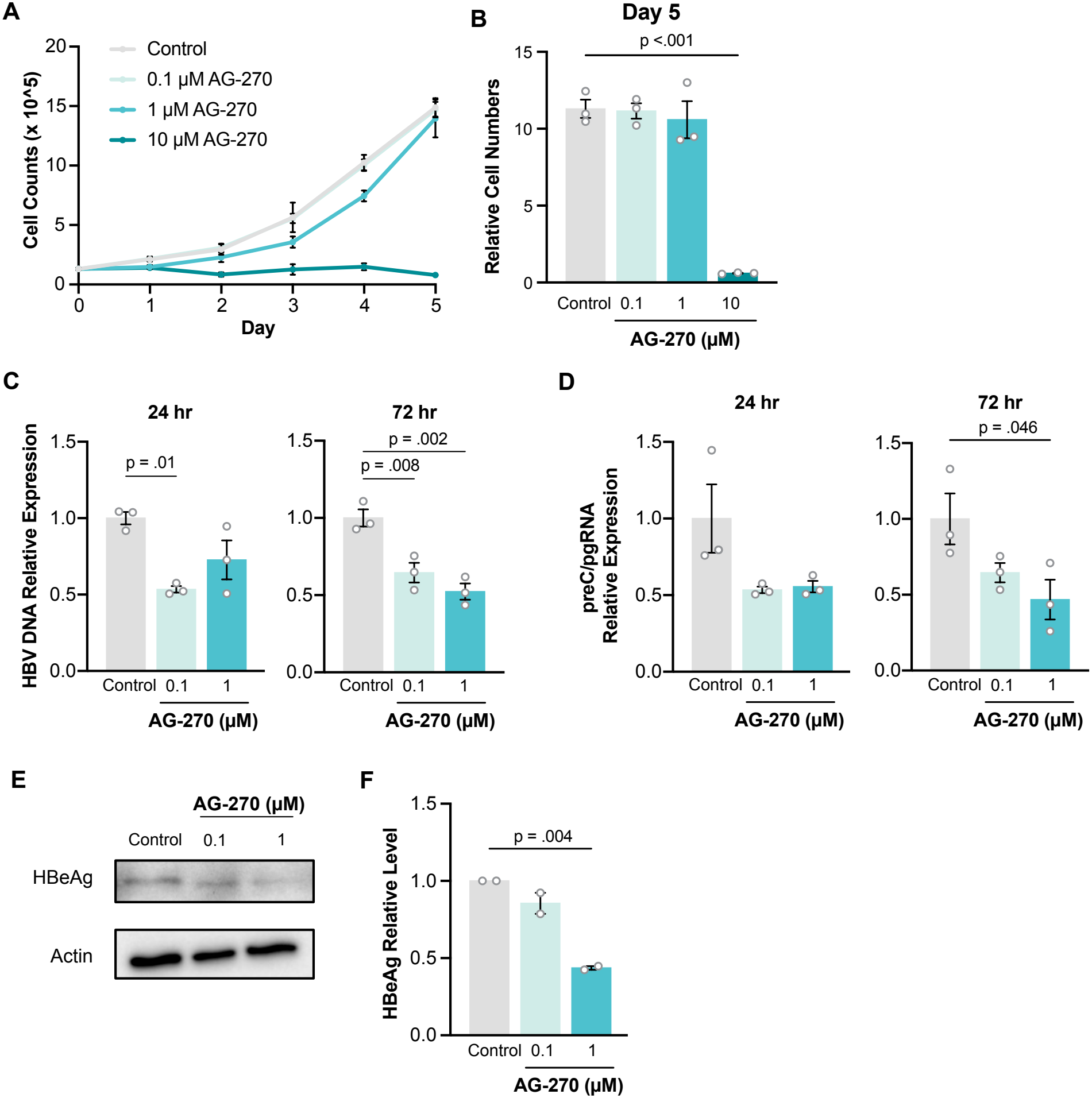
MAT2A inhibition by AG-270 suppresses cell proliferation and HBV replication. (A) Growth curves of UP7-4 cells treated for 5 days with AG-270. Color = treatment. (B) UP7-4 cell number relative to day 0 at day 5. Color = treatment. (C) Intracellular HBV DNA levels after (left) 24 hr and (right) 72 hr of AG-270 treatment. (D) HBV preC/pgRNA after (left) 24 hr and (right) 72 hr of AG-270 treatment normalized to control. (E) Representative western blot of HBeAg in cell lysates after 24 hr of AG-270 treatment. (F) HBeAg band intensity from (E) normalized to Actin and expressed relative to control. Data are (mean ± SEM), n = 2-3. Statistical significance was determined by one-way ANOVA with Dunnett’s multiple-comparison test versus control.

We next asked if these non-cytostatic concentrations (0.1 µM and 1 µM) of AG-270 could have an effect on HBV replication in UP7-4 cells. Treatment with both 0.1 µM and 1 µM AG-270 reduced intracellular HBV DNA levels after 72 hrs treatment (**Figure 2C**). 1 µM AG-270 also decreased the expression of preC/pgRNA after 72 hrs treatment (**Figure 2D**). We also confirmed that 24 hrs treatment with 1 µM AG-270 reduced the levels of intracellular HBeAg protein levels by 56% (**Figure 2E and 2F**). These results indicate that inhibiting MAT2A with AG-270 suppresses HBV replication at non-cytostatic concentrations, with effects on viral DNA, RNA and HBeAg levels.

### Methionine restriction phenocopies MAT2A inhibition effects by AG-270

To independently test our approach of targeting the methionine cycle in HBV-infected cells, we next asked whether methionine restriction could phenocopy AG-270 treatment. To answer this, we cultured UP7-4 cells in media containing a range of methionine concentrations from 0 µM – 200 µM. Standard DMEM contains 200 µM methionine, whereas physiological plasma methionine in adults ranges from 15.7 to 39.4 µM (19).

Methionine restriction reduced proliferation in a dose dependent manner, with 1 µM and 0 µM methionine media also reducing cell numbers (**Figure 3A** and **Figure 3B**). Methionine restriction caused similar effects on proliferation in Hep3B cells (**Figure S3A** and **S3B**).

**Figure 3.**
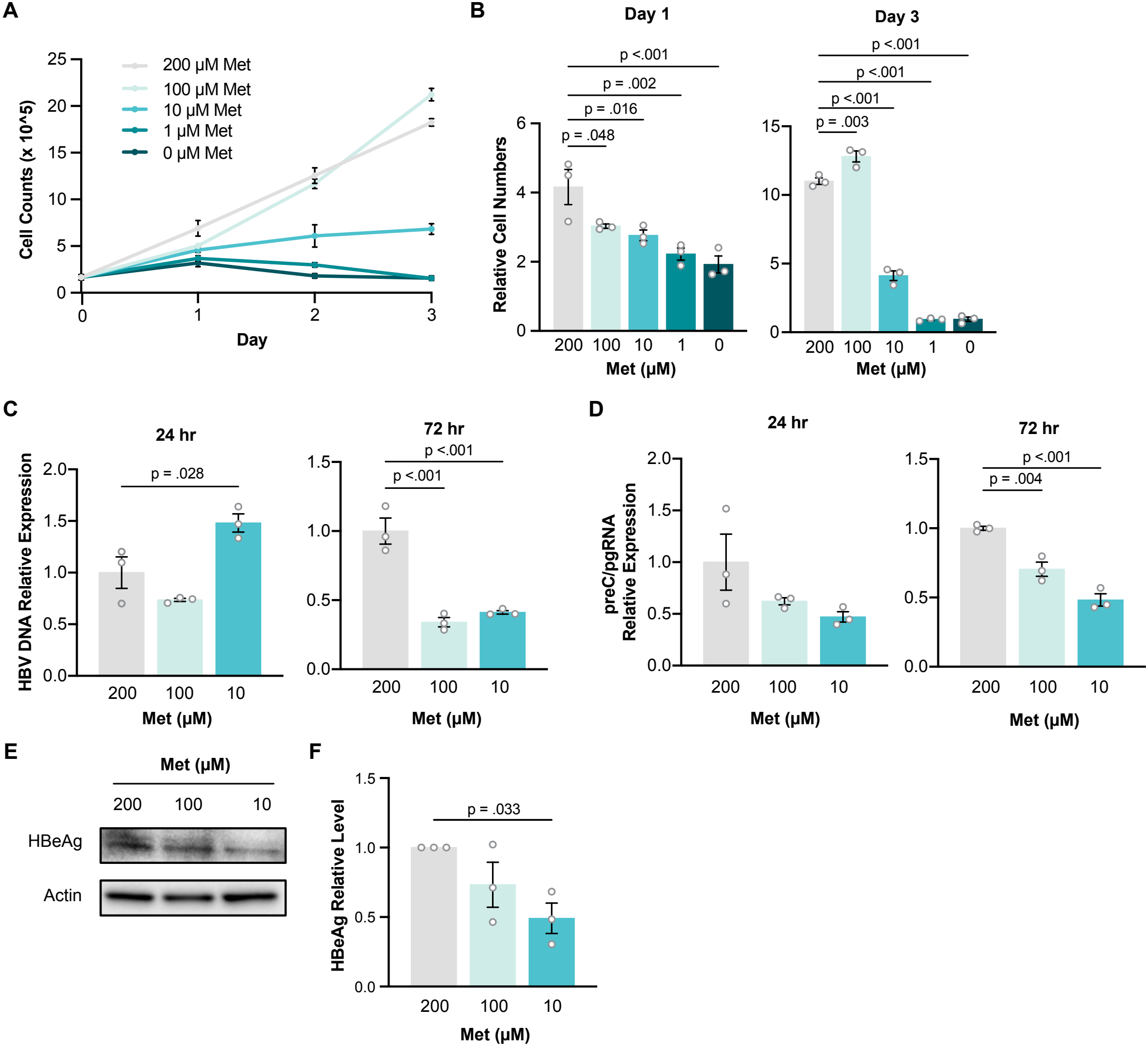
Methionine restriction phenocopies the effects of MAT2A inhibition. (A) Growth curves of UP7-4 cells cultured for 3 days with different concentrations of methionine. Color = methionine media concentration. (B) UP7-4 cell number relative to day 0 at (left) day 1 and (right) day 3. Color = methionine concentration. (C) Intracellular HBV DNA levels after (left) 24 hr and (right) 72 hr of culture in different methionine concentrations. Color = methionine concentration. (D) HBV preC/pgRNA after (left) 24 hr and (right) 72 hr of culture in different methionine concentrations. Color = methionine concentration. (E) Representative western blot of HBeAg in cell lysates after 24 hr of culture in different methionine concentrations. (F) HBeAg band intensity from (E) normalized to Actin and expressed relative to control. Data are mean ± SEM, n = 3. Statistical significance was determined by one-way ANOVA with Dunnett’s multiple-comparison test versus control.

We then determined whether HBV replication is reduced by methionine restriction. We cultured UP7-4 cells for 72 hours in 200 µM, 100 µM and 10 µM methionine. Cells cultured in 100 µM or 10 µM methionine media had reduced intracellular UP7-4 HBV DNA levels when compared to cells cultured in 200 µM methionine (**Figure 3C**). Cells cultured in 100 µM or 10 µM methionine media for 72 hrs also had reduced HBV preC/pgRNA (**Figure 3D**). Immunoblotting showed that 10 µM methionine cultured cells had reduced HBeAg protein expression (**Figure 3E** and **3F**). Together, these data show that methionine restriction phenocopies MAT2A inhibition by suppressing HBV DNA, RNA and protein expression. This supports a role for the methionine cycle during HBV replication that can be targeted via pharmacological and dietary approaches.

## Discussion

In this study, we used two independent approaches in two different HBV cell line models to show that targeting methionine metabolism is a potential strategy to reduce HBV replication. First, we inhibited MAT2A, the enzyme that converts methionine to SAM, with AG-270. AG-270 is a small molecule inhibitor that has been used to treat advanced malignancies (solid tumors and lymphoma) with homozygous *MTAP* deletion in a phase I clinical trial, based on the synthetic-lethal dependency of *MTAP*-deleted cancers on MAT2A (18, 20–22). MTAP loss causes its substrate MTA to accumulate, which partially inhibits PRMT5 and sensitizes these cells to further reductions in SAM (21, 22). MAT2A has since become the focus of broad pharmaceutical and biotechnology development, with additional inhibitors entering clinical testing, including IDE397 and the AI-designed compound ISM3412 (23, 24). Using LC-MS metabolomics, we showed that AG-270 altered UP7-4 cellular metabolism. AG-270 also reduced HBV replication in UP7-4 and Hep3B cells, as shown by lower levels HBV DNA, preC/pgRNA, and HBeAg at AG-270 concentrations that did not impair cell proliferation. We also used media methionine restriction as an independent second approach to confirm the effects of targeting methionine metabolism. Methionine restriction reduced HBV replication in both UP7-4 and Hep3B cells, similar to the effects of AG-270 treatment.

Our metabolomic profiling showed that AG-270 treatment of HBV-infected cells altered metabolic pathways beyond the methionine cycle. This is consistent with data from multi-omic profiling of rats treated with MAT2A inhibitor AZ’9567, in which transsulfuration and lipid metabolic pathways are impacted (25). A separate study shows that inhibiting the methionine cycle in glioblastoma cells with AG-270 or [aristeromycin](https://www-sciencedirect-com.libproxy2.usc.edu/topics/pharmacology-toxicology-and-pharmaceutical-science/aristeromycin), a naturally occurring compound that inhibits S-adenosylhomocysteinase (AHCY) activity, impairs mitochondria function and redox and antioxidant metabolism, and increases oxidative stress and lipid peroxidation (26). Similar effects are seen in vivo, for example one mouse study of patient-derived xenografts of RAS-driven colorectal cancer, performed metabolomics on tumor, plasma and liver. They show that dietary methionine restriction altered methionine and sulfur-related metabolism in the liver, including taurine and hypotaurine metabolism, cysteine and methionine metabolism, glutathione metabolism, glycine, serine and threonine metabolism, and phenylalanine, tyrosine and tryptophan biosynthesis (19, 27). Our study shows overlap with several of these pathways in HBV-infected cells treated with AG-270, suggesting some conserved effects of MAT2A inhibition between models.

In our study, glycerophospholipid metabolism was upregulated after AG-270 treatment, with cells treated with 1 µM AG-270 having increased levels of CDP-choline and phosphoethanolamine. One glycerophospholipid, phosphatidylcholine (PC) is the most abundant phospholipid in mammalian membranes, and can be generated by using CDP-choline (the Kennedy pathway) or by SAM-dependent methylation of phosphatidylethanolamine via PEMT (**Figure S4**) (28). The two routes are reciprocally regulated: disruption of either pathway upregulates the other to preserve PC synthesis, *Pemt*-null mice showed a 60% increase in the active form of CTP:phosphocholine cytidylyltransferase-α (CTα), the rate-limiting enzyme of the CDP-choline pathway, with hepatic PC levels maintained (29). On the other hand, liver specific CTα-deficient mice increased PEMT flux by 2-fold (30). Previous studies show that the HBV envelope and HBsAg are enriched in PC (31, 32), and HBV infection promotes both hexosamine biosynthesis pathway and PC biosynthesis (6). HBV replication also depends on PC-biosynthetic enzymes including CHKA, PCYT1A, and LPP1 that inhibition of these gene expression suppresses the virus replication (6, 33). Our observation that CDP-choline and phosphoethanolamine accumulate under MAT2A inhibition is consistent with such a compensatory shift toward the choline branch, although our polar metabolomics measures pathway intermediates rather than flux. MAT2A inhibition therefore impairs a lipid pathway that HBV replication depends on and highlights a potential methylation-linked route by which lowering SAM could reduce HBV replication. However, there have been no studies showing how AG-270 affects the lipidome.

Hypoxanthine and inosine were the most reduced metabolites after AG-270 treatment. Both are involved in purine metabolism, which is required to synthesize new virus RNA and DNA. Host cells can make purines de novo or salvage them, and AG-270 limits both. De novo purine synthesis requires one-carbon units from the interconnecting folate cycle, which the methionine cycle feeds into (34). Purine salvage recycles adenine released from MTA by MTAP (9), therefore the reduction in MTA after AG-270 treatment could also limits adenine for purine salvage. Other studies show that methionine restriction can downregulates purine and pyrimidine metabolism. For example, methionine restriction reduces viral lytic DNA synthesis and prevents late gene expression in EBV-infected B cells (13). HBV replicates its genome by reverse transcription of pgRNA, which requires purines for both RNA and DNA synthesis (35). As a result, purine limitation may contribute to the reduced HBV DNA we observed, although our metabolomics did not quantify the purine deoxynucleoside triphosphates used in reverse transcription, so a direct effect on these pools remains to be established. Together, our data suggests that MAT2A inhibition limits nucleotide and phospholipid metabolism, which are both required for HBV replication, and their combined limitation may partially explain how AG-270 reduced HBV replication in or study.

UP7-4 cell proliferation was only significantly reduced at the highest doses of AG-270 or the lowest levels of media methionine, potentially decoupling the effects on HBV from cellular proliferation. These findings align with a previous study which discovered that acute methionine deprivation induces cell cycle arrest in multiple liver cancer cells and inhibits cell proliferation at concentrations of methionine below 5 μM (36). Similarly, a different MAT2A inhibitor, FIDAS-5, induces cell cycle arrest and DNA damage in liver cancer cells (Huh7 and Hep3B) (36). Multiple studies have shown that HBV replication is linked to cellular proliferative activity. HepG2.2.15 cells that produce replicating HBV show reduced proliferation relative to parental HepG2 cells, with G1 arrest and altered expression of cell cycle regulators including p53, p21, Rb, and cyclin E, indicating that HBV promotes cell cycle arrest (37). Consistent with this, other studies show increased HBV replication during cell cycle arrest (38, 39). In this study, we showed that targeting the methionine cycle led to reduced HBV replication even when cells were still proliferating, suggesting a direct requirement for methionine and SAM for HBV replication.

Both AG-270 and methionine restriction lowered levels of the secreted viral antigen HBeAg, HBV DNA and RNA. HBeAg is a marker of both active viral replication and is an immunomodulatory protein (40, 41). HBeAg reprograms pro-inflammatory macrophages to blunt their antiviral response (42). This reprogramming, along with HBeAg-induced macrophage cell death, could help HBV evade immune clearance and establish persistence. This suggests that targeting the methionine cycle could reduce HBV immune evasion. If reproduced in vivo, the reduced HBeAg levels we observed under MAT2A inhibition and methionine restriction could therefore maintain macrophage activity and antiviral immune function. Our study does not answer this as we only used hepatocyte-derived cells, but future studies should address this. A similar role for methionine metabolism in viral immune evasion has been described for EBV, where methionine and one-carbon metabolism sustain methylation-based silencing of immunogenic viral antigens, which can be targeted using dietary methionine restriction to de-repress those antigens to enhance immune recognition in vivo (13). Although the potential mechanisms differ, both point to methionine metabolism as a shared pathway of viral gene regulation and host immune control.

Overall, our findings identify methionine metabolism as a key player in HBV replication and show that disrupting it using two independent approaches, MAT2A inhibition and methionine restriction, suppresses HBV replication in two cell line models of HBV replication. MAT2A inhibitors such as AG-270 are already in clinical testing and dietary methionine restriction has been investigated in gerotherapeutics, raising the possibility of repurposing these approaches as a potential therapeutic against HBV.

## Methods

### Cells

UP7-4 cells were generously provided by James Ou’s Lab (University of Southern California Keck School of Medicine, Department of Immunology and Immune Therapeutics). These cells were routinely passaged and cultured in Dulbecco’s Modified Eagle Medium (DMEM) supplemented with 10% fetal bovine serum (FBS) and 1% penicillin-streptomycin in a humidified incubator set at 37°C with 5% CO_2_. For experimental treatments, UP7-4 cells were maintained in the same culture medium for 24 hours to ensure proper adhesion. Subsequently, they were gently washed with dPBS and then treated with DMEM containing the desired concentrations of methionine or compound.

### Cell proliferation

In the cell proliferation assays, single cells suspended in complete DMEM were seeded into 6-well plates at a density of 2.5 x 10^5^ cells per well, with triplicate samples for each condition. Following a 24-hour incubation period, the growth medium was replaced with the specified treatment media, which was refreshed daily. The cell counts under various treatment conditions were determined using Trypan blue exclusion and TC20 Automated Cell Counter (BioRad).

### Cell viability and IC_50_ determination

UP7-4 cells were seeded at 5,000 cells per well in 96-well plates in triplicate and allowed to attach and grow to approximately 30% confluence. Medium was then replaced with medium containing AG-270 at seven concentrations, alongside untreated control wells, and was refreshed daily with a total volume of 200 µL per well. After 72 hours of treatment, 100 µL of medium was removed from each well and 90 µL of CellTiter-Glo reagent (Promega) was added, mixing by pipetting to ensure complete lysis. Plates were incubated at room temperature for 10 min, after which 100 µL of the resulting mixture was transferred to a opaque-walled 96-well plate and luminescence was measured on a FilterMax F5 Multi-Mode Microplate Reader (Molecular Devices). Luminescence values were normalized to untreated controls, and IC_50_ values were determined by fitting a four-parameter logistic curve to log(concentration) versus normalized response in GraphPad Prism.

### Immunoblotting

Cells were washed with ice-cold PBS and lysed using lysis buffer containing Halt Protease and Phosphatase Inhibitor Cocktail (Thermo Scientific). Samples were vortexed every 5 minutes for 15 minutes, then were centrifuged at max speed for 10 minutes at 4°C. Protein lysates were separated by sodium dodecyl sulfate-polyacrylamide gel (BioRad) electrophoresis and were transferred to PVDF membranes. All membranes were incubated with the indicated primary antibodies diluted in TBS-T with 5% bovine serum albumin overnight at 4°C. After 3 TBS-T washes, membranes were incubated with secondary antibody and developed with Forte-HRP. Membranes were scanned using ChemoDoc Imaging Systems (BioRad). Antibodies used in this study: β-actin (Cell Signaling Technology, #3700S), and HBeAg (prepared in James Ou Lab at University of Southern California, Keck School of Medicine)

### RT-qPCR

Total RNA was extracted using the RNeasy MiniKit (Qiagen), followed by the synthesis of complementary DNA using the iScript cDNA synthesis kit (BioRad). RT-qPCR was performed using CFX Opus 384 Real-Time PCR Systems (BioRad) with Power SYBR™ Green PCR Master Mix (Applied Biosystems). The relative expression levels were normalized to the RPLPO housekeeping gene, and details of all primers used are provided in Table 1.

**Table 1.**
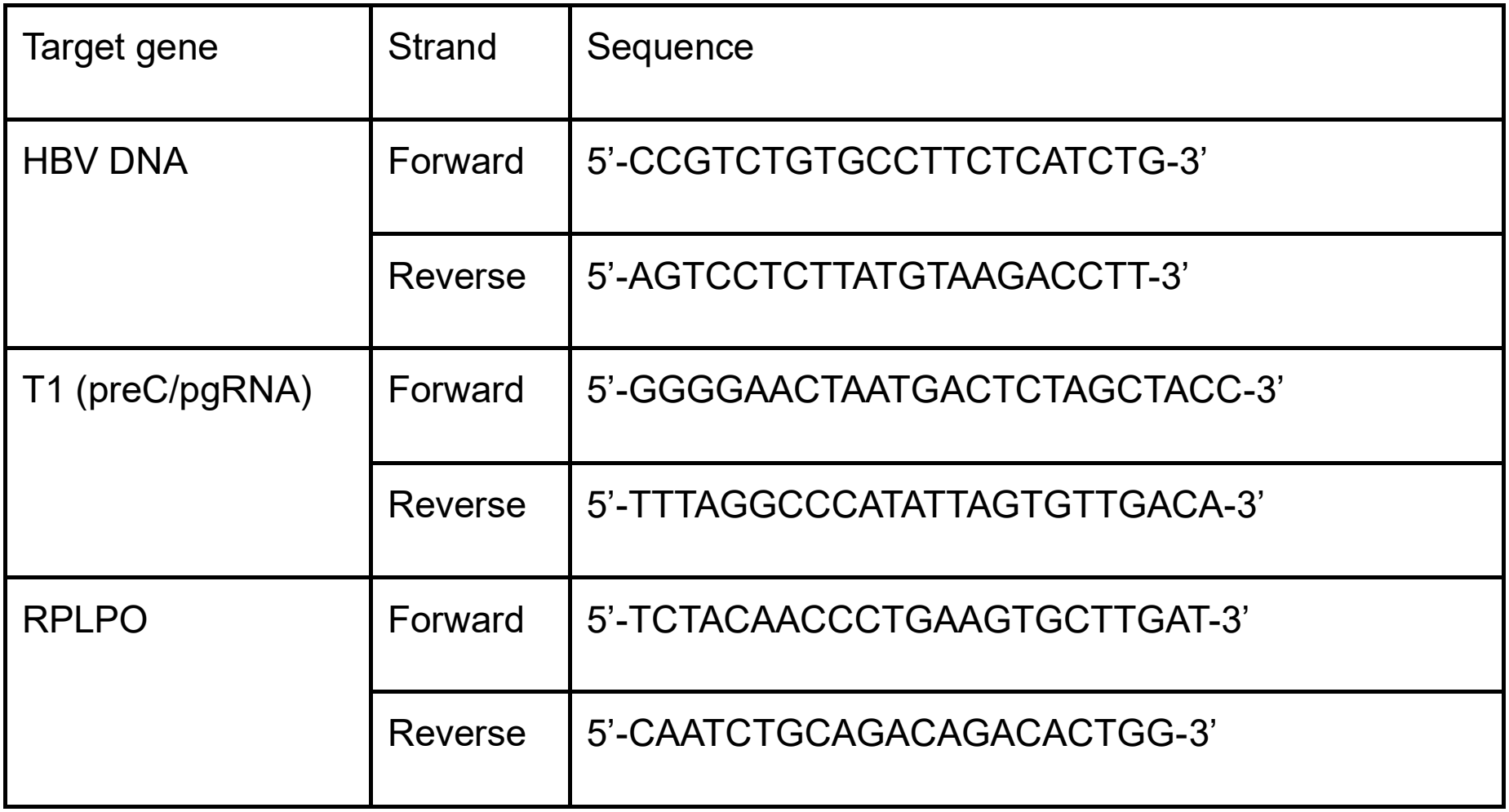
RT-qPCR primers.

### LC-MS/MS metabolomics

UP7-4 cells were seeded in triplicate in 6-well plate. For ^13^C_5_-L-Methionine isotope tracing, cells were washed once with dPBS after overnight incubation and cultured for an additional 24 hr in 2 mL methionine-free DMEM supplemented with 100 µM ¹³C₅-L-methionine tracer (Cambridge Isotope Laboratories), 10% dialyzed FBS, and either AG-270 (0.1 or 1 µM) or vehicle. After the 24 h labeling period, cellular metabolites were extracted as described below. In a parallel experiment, cell numbers were determined by trypan blue exclusion using a TC20 Automated Cell Counter (Bio-Rad) for normalization.

For polar metabolites extraction, cells were washed with chilled dPBS and 500 μL of ice cold extraction solvent (LCMS-grade 80% methanol in water) was added to each well. Plates were incubated at −80 °C for 20 min, after which cells were scraped, vortexed every 10 min over a 30 min period on ice, and centrifuged at maximum speed for 10 min at 4 °C. The supernatant was collected and dried under vacuum concentration. Dried metabolites were reconstituted in acetonitrile:water (1:1) prior to mass spectrometry analysis. We performed metabolomics at the USC Alfred E. Mann Multi-Omics Mass Spectrometry Core as we used previously (45). We injected each sample onto a SeQuant ZIC-pHILIC Column (5 µm, 2.1 × 150 mm; Millapore Sigma) on a Vanquish Flex UHPLC System (Thermo Fisher Scientific) with a flow rate of 100 µl min^−1^ and an optimized gradient of solvent A (water/20 mM ammonium carbonate, pH 9.8) and solvent B (acetonitrile) as follows: 0 min/97% B, 1 min/97% B, 28 min/75% B, 39 min/50% B, 44 min/20% B, 45 min/20% B, 45 min/97% B and 60 min/97% B. The Vanquish Flex UHPLC was coupled to a hybrid quadrupole-orbitrap mass spectrometer (Q Exactive, Thermo Fisher Scientific), and we acquired mass spectra in full MS/data-dependent MS2 mode, alternating between positive and negative ion polarities.

The source parameters were set as follows: a source voltage of 3.5 kV, source temperature of 275 °C, sheath gas of 45, auxiliary gas of 10, sweep gas of 2 and capillary temperature of 320 °C. Full scans were performed across an m/z range of 70–1,050 with the following settings: an automated gain control (AGC) target of 5 × 106, a maximum injection time of 100 ms, and a resolution of 70,000 at m/z 200. Up to five consecutive MS/MS scans were acquired per full scan with the following parameters: quadrupole isolation of charge states 1–7; isolation window of 0.6 m/z; normalized collision energies of 20, 30 and 40; dynamic exclusion of 30 s; AGC target of 1 × 105; maximum injection time of 100 ms; and resolution of 17,500 at m/z 200. Data processing and metabolic pathway analysis were performed following our previous used protocol (43).

### Statistics

See individual methods and results sections for detailed explanations.

## Lead contact

Requests for further information and resources should be directed to and will be fulfilled by the lead contact, Peter Mullen.

## Materials availability

This study did not generate new unique reagents.

## Data and code availability

Any additional information for data reported in this paper is available from the lead contact upon request.

## Acknowledgments

P.J.M. is supported by the American Cancer Society RSG-26-1616464-01-CCB-W25, the American Lung Foundation COVID-920798, the Donald E. and Julia B. Baxter Foundation, the Wright Foundation and the Margaret E Early Medical Research Trust. E.E. is supported by the NIH NCI 1F31CA310639-01A1.

## Author contributions

Conceptualization, P.J.M.; Methodology, X.S., S.E.P., G.W., W.C., and P.J.M.; Formal Analysis, X.S., S.E.P., E.E., G.W., and W.C.; Investigation, X.S., S.E.P., E.E., G.W., W.C., and P.J.M.; Resources, P.J.M.; Data Curation: X.S., S.E.P., E.E., G.W., W.C., and P.J.M.; Writing – Original Draft, X.S. and P.J.M.; Writing – Review and Editing, X.S. and P.J.M. with input from all authors; Visualization, X.S., and S.E.P.; Supervision, W.C., and P.J.M.; Project Administration, P.J.M.; Funding Acquisition, P.J.M.

---

**Figure S1.**
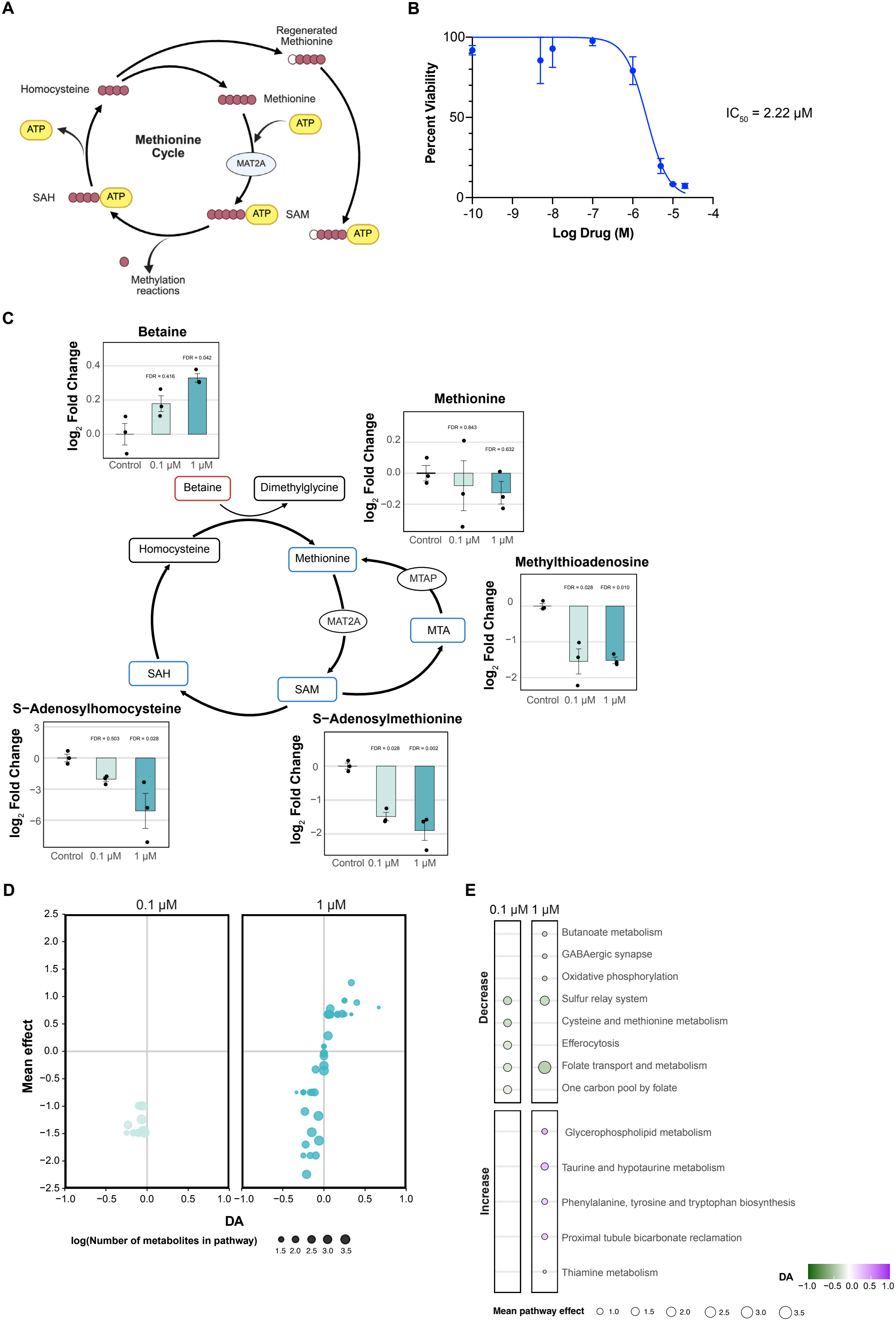
Metabolic changes in AG-270 treated UP7-4 cells. (A) Schematic of ^13^C_5_-methionine tracing through the methionine cycle. Filled circles are ^13^C-labelled carbons, and open circles are unlabeled ^12^C carbons. M+5 SAM is generated from ^13^C_5_-methionine taken up from the media. M+4 SAM is generated from M+4 methionine on a second turn through the cycle. (B) IC_50_ of AG-270 in UP7-4 cells. Data are mean ± SEM, n = 3. (C) Changes in methionine cycle metabolites in UP7-4 cells treated with AG-270. Color = treatment. Data = log_2_ fold change versus vehicle control ± SEM, n = 3. Values above bars are Benjamini–Hochberg-adjusted *p* values (FDR) from limma t-tests versus control. (D) Differential abundance (DA) score vs mean effect of KEGG metabolic pathways in (left) 0.1 µM AG-270 and (right) 1 µM AG-270 treated cells versus control. Dot size = number of detected pathway metabolites. *p* values were adjusted by the Benjamini–Hochberg method. (E) Top decreased and increased DA pathways from each treatment group. Color = DA score. Size = mean pathway effect.

**Figure S2.**
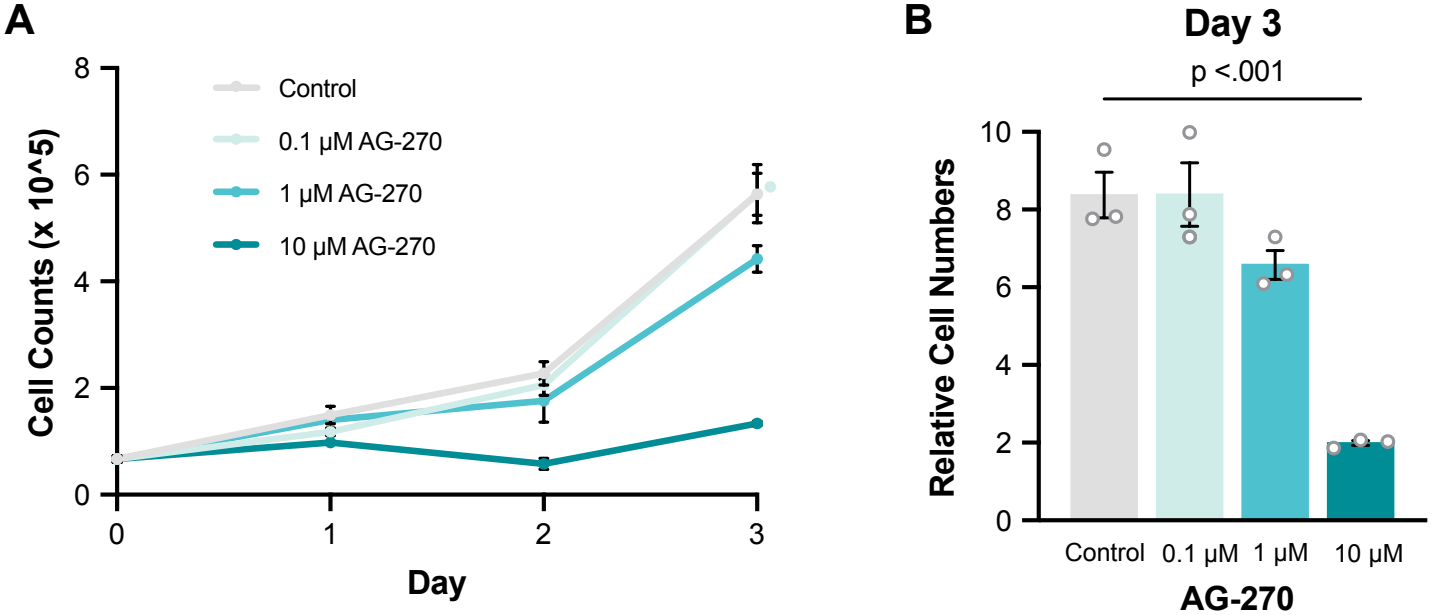
AG-270 suppresses Hep3B proliferation in a dose-dependent manner. A) Growth curves of Hep3B cells treated for 3 days with AG-270. Color = treatment. (B) Hep3B cell number relative to day 0 at day 3. Color = treatment. Data are mean ± SEM, n = 3. Statistical significance was determined by one-way ANOVA with Dunnett’s multiple-comparison test versus control.

**Figure S3.**
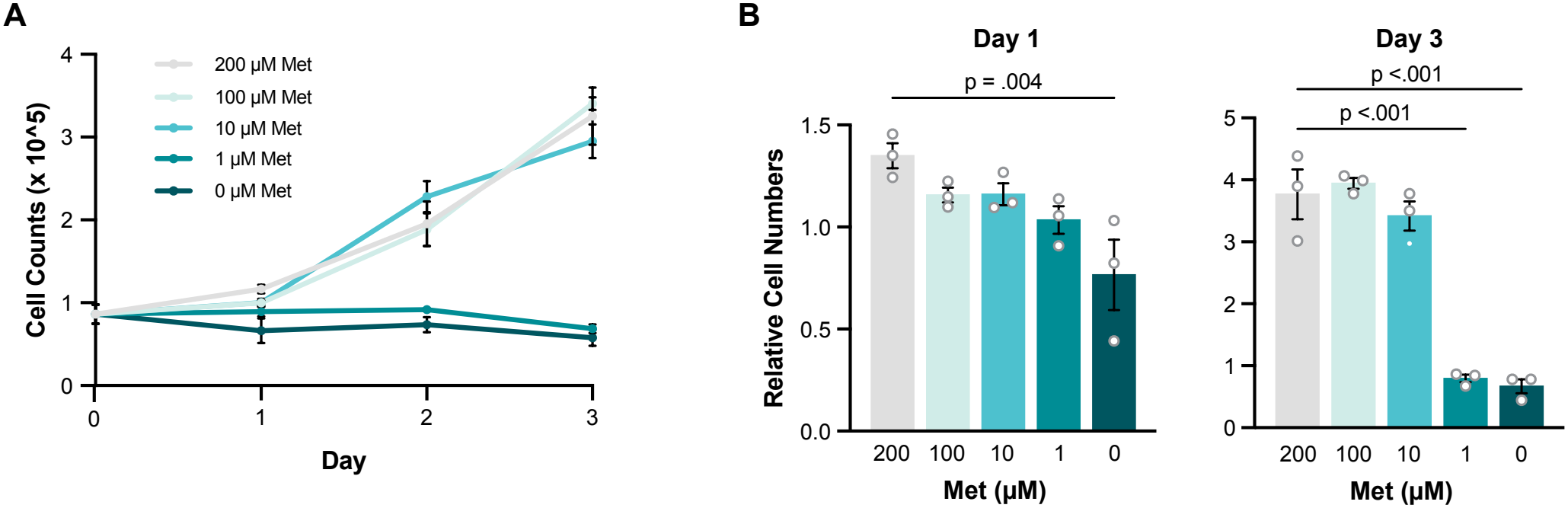
Methionine restriction suppresses Hep3B proliferation. (A) Growth curves of Hep3B cells cultured for 3 days with different concentrations of methionine. Color = methionine media concentration. (B) Hep3B cell number relative to day 0 at (left) day 1 and (right) day 3. Color = methionine concentration. Data are mean ± SEM, n = 3. Statistical significance was determined by one-way ANOVA with Dunnett’s multiple-comparison test versus control.

**Figure S4.**
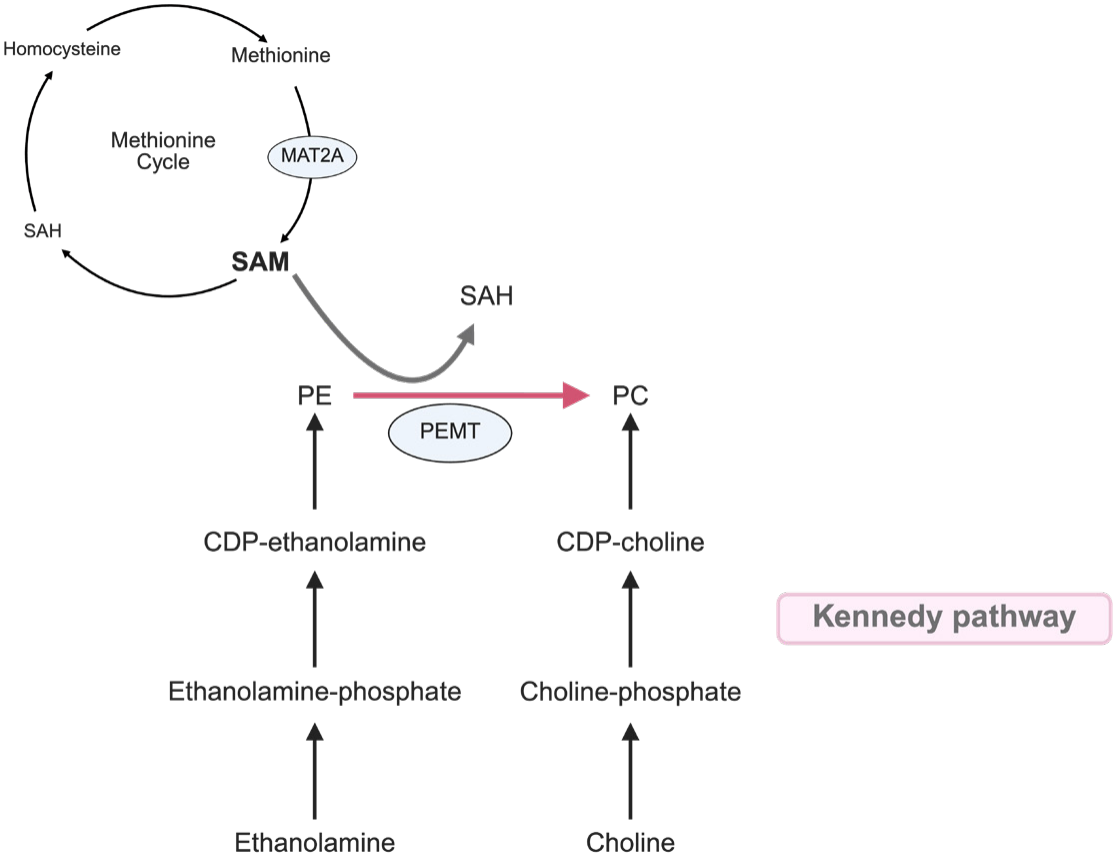
Coupling of the methionine cycle to PC synthesis. Schematic of two PC synthesis pathways. (Left) the PEMT pathway. (Right) the Kennedy pathway.

